# A capsule-tolerant *Acinetobacter baumannii* phage infects via the outer membrane porin CarO and tolerates insertion of a capsular depolymerase payload

**DOI:** 10.64898/2026.12.15.773982

**Authors:** Sophia Lorenz, Dann Turner, Marjan Veljkovic, Lars Fieseler, Vásárhelyi Bálint Márk, Bálint Kintses, Hugo Oliveira

## Abstract

*Acinetobacter baumannii* is a multidrug-resistant pathogen and a major global health concern. Most therapeutic *Acinetobacter* phages isolated to date are capsule-dependent and highly specific to capsular types, which limits their host range and accelerates resistance development. Here, we report a novel orphan and capsule-tolerant phage SL01, that infects both capsulated and capsule-deficient *A. baumannii* strains. Comparative genomics, resistant mutant analysis, and complementation assays indicated the conserved outer membrane protein CarO as the receptor. SL01 encodes a predicted unusually long central tail fiber which we hypothesise may provide access to CarO and contribute to its unique infection profile. SL01 lacks detectable capsular degrading activity yet retained infectivity across multiple capsular types, suggesting a new alternative adsorption mechanism for receptor access. It also retained activity against capsule-deficient mutants and acted as a complementary agent when combined in a cocktail with a capsule-dependent phage, improving antibacterial activity and delaying the emergence of bacterial regrowth. Furthermore, engineered phage SL01::*dpo*, designed to express a capsular depolymerase as a payload, gained enhanced antibacterial efficacy. Together, these findings expand the known diversity of *A. baumannii* phage infection strategies, highlight the advantages of combining mechanistically distinct phages, and demonstrate the potential of synthetic phage engineering to improve antibacterial efficacy.

## INTRODUCTION

Antimicrobial resistance (AMR) is one of the most urgent challenges in global public health, referring to the ability of certain bacteria to survive antibiotic treatment [1]. As a major example of this threat, *Acinetobacter baumannii* is a Gram-negative bacterium that employs multiple AMR mechanisms and is classified by the World Health Organization as a critical priority pathogen [2]. It spreads easily in hospital intensive care units, particularly affecting critically ill patients, and is associated with severe infections such as pneumonia, urinary tract infections, and bloodstream infections [3]. An annual report estimated that *A. baumannii* was responsible for approximately 500,000 infections worldwide in 2019 [4].

Bacteriophages are viruses that specifically infect bacteria [5] and are seen as alternative strategies to treat AMR bacterial infections. However, most *A. baumannii* phages identified to date rely on tail-associated depolymerases (DPOs) to recognize and degrade specific bacterial capsule types, a key virulence factor and primary receptor for phage infection [6]. This makes *A. baumannii* phage extremely specific, as *A. baumannii* has over 200 capsule variations encoded by a diverse ‘K locus’ (KL) [7], thereby severely restricting host range and clinical usefulness. Moreover, selective pressure from capsule-targeting phages frequently drives *A. baumannii* to capsule loss or mutation, leading to rapid phage resistance [8, 9].

Recent studies have revealed the existence of capsule-independent phages in *A. baumannii* [10, 11] as well in many other models such as *Klebsiella pneumoniae* [8, 12, 13] and *Escherichia coli* [14], which exploit cell surface receptors such as glycolipids, lipopolysaccharides (LPS) and membrane proteins [15]. These phages generally display broader host ranges and therefore hold great promise for wider therapeutic applications, by expanding their host range beyond capsule specificity. Despite this potential, the molecular mechanisms governing alternative phage–*A. baumannii* interactions remain poorly characterized, with recent cases reporting a porin identified (CarO) and other membrane molecules as alternative receptors to the capsule [11, 16].

Here, we sought to explore these alternative phage-host interactions. We isolated the capsule-tolerant phage SL01 which encodes a predicted long central tail fiber and recognizes multiple KL types through the outer membrane receptor CarO, without requiring DPO-mediated capsule degradation. This suggests a potentially novel adsorption mechanism to bypass capsule specificity. SL01 was combined with a capsule-dependent phage, enhancing antibacterial activity and reducing resistance. Engineering SL01 to express a DPO further improved capsule degradation, potentially facilitating receptor access, and highlighted the potential of combining natural capsule-tolerant infection with synthetic engineering to enhance phage efficacy against drug-resistant *A. baumannii*.

## RESULTS

### Isolation and morphological characterisation of a capsule-tolerant *A. baumannii* phage

To isolate phages that utilize non-capsular receptors, an enrichment strategy was employed based on capsule-deficient bacteriophage-insensitive mutants (BIMs), generated from a diverse panel of *A. baumannii* strains representing various KL types (**Table S1 and S2**). These spontaneous mutant cells are readily generated under selective pressure from capsule-dependent phages and served to exclude capsule-dependent phages from the enrichment culture [8, 9, 17, 18] (**Figure 1**). *A. baumannii* BIMs were first assessed for changes in capsule production. Using a density gradient assay, BIMs demonstrated, in most cases, a higher buoyant density compared to the wild-type (WT) parental strains, suggesting partial or complete capsule loss (**Table S3** and **Figure S1**). This capsule reduction also correlated with a loss of virulence, as BIMs showed susceptibility to serum-mediated killing compared to WT strains (**Figure S2**). However, this phenotype was not universal, as BIM_KL1 (SL01) and BIM_KL45 (B9) maintained and increased capsule production, respectively, and a relatively high bacterial counts following serum exposure.

**Figure 1.**
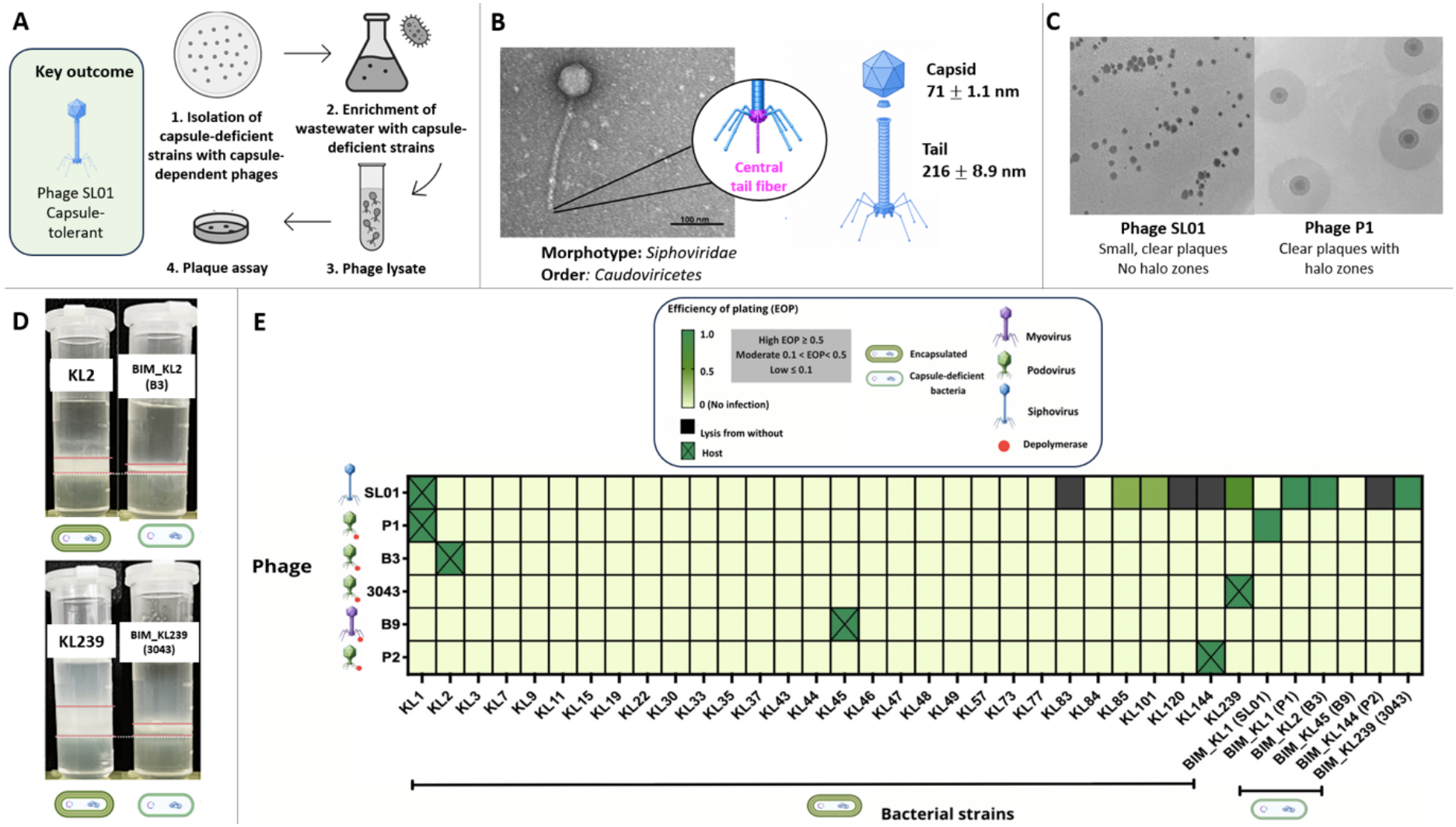
Isolation and characterization of the capsule-tolerant phage SL01. (A) Enrichment strategy using capsule-deficient *A. baumannii* BIMs for selective isolation of capsule-tolerant phages from wastewater. BIMs capsule production was confirmed with a silica gradient test. (B) TEM image of phage SL01 showing siphovirus-like morphology. Scale bar, 100 nm. (C) Plaque morphology of phage SL01 showing plaques with a diameter of 1.01 ± 0.26 mm and no halo formation, suggesting the absence of DPO activity. (D) Silica gradient test (E) Host range analysis showing that phage SL01 infects multiple A. *baumannii* KL types and retains infectivity against three capsule-deficient mutants, consistent with a capsule-tolerant infection mechanism.

Enrichment of environmental samples using these BIMs led to the isolation of the *A. baumannii* phage SL01 (**Figure 1**). Morphologically, phage SL01 produced small, clear plaques lacking halo zones, indicating no detectable depolymerase activity [8, 15]. Transmission electron microscopy (TEM) analysis classified phage SL01 within the order *Caudoviricetes*, exhibiting a siphovirus morphology, with a non-contractile tail measuring 216 ± 8.9 nm and an icosahedral capsid with a diameter of 71 ± 1.1 nm.

One-step growth analysis on the KL1 propagation host gave a latent period of approximately 50 min and a burst size of approximately 200 PFU/mL (**Figure S3**). Phage SL01 was also screened for antimicrobial-resistance, virulence and toxin-encoding genes, none of which were detected.

The lytic profile of phage SL01 was evaluated across a diverse panel of 30 *A. baumannii* strains representing various KL types and against BIMs (**Figure 1**). Infectivity was quantified using Efficiency of Plating (EOP) assays, demonstrating that phage SL01 was observed to infect both capsular and capsule-deficient strains. Productive infection was restricted to 4 of the 30 wild-type strains, namely *A. baumannii* KL1, KL85, KL101 and KL239 strains. Lyses from without was observed in KL83, KL120 and KL144. Regarding the BIM panel, not all mutants exhibited reduced capsule production, displaying instead varying degrees of capsule alteration (**Table S3**). Notably, SL01 retained productive infectivity against 3 of the 6 BIMs presented, corresponding to mutants with reduced capsule production. One additional BIM exhibited lysis from without. Overall, SL01 was able to infect strains representing 5 different KL types when both capsulated and capsule-deficient cells were considered. The ability of SL01 to infect selected strains representing different KL types, together with its retained infectivity against BIMs exhibiting reduced capsule production, suggests that SL01 may recognise a conserved, non-capsular membrane receptor.

### Phage SL01 represents a novel *Caudoviricetes* lineage, encoding a predicted long central tail fibre

Phage SL01 has a 51,054-bp genome containing 67 genes and no tRNA-encoding genes. Approximately 35% of its protein-coding genes were assigned putative functions, including roles in DNA packaging and virion structure (e.g., capsid, tail, and baseplate proteins, and terminase subunits), DNA replication and recombination (e.g., DNA polymerase and DNA ligase), and host cell lysis (e.g., endolysins and holins). PhageAI predicted SL01 to be virulent, a classification supported by manual inspection of the genome, which revealed no integrase-encoding genes. Furthermore, no DPO-encoding genes were identified using in-deep bioinformatic analysis. BLASTn searches against the nr database returned only a single, limited, alignment to *Acinetobacter* phage XC38, with just 6% coverage and 77% identity (**Figure 2A**). This alignment includes a single gene encoding a large putative tail-associated protein. At the amino acid level, this protein shared 75.02% sequence identity with the unusually large SL01 protein comprising 2,878 amino acids, which was predicted to function as a central tail fibre (**Figure 2A**). Using AlphaFold, the central tail fiber protein was partially modeled and assembled to visualize the putative protein structure (**Figure S4**). The N-terminal region (aa 1–927) contained several beta-sandwich domains predicted to anchor the fiber to the tail tip of SL01. These domains were followed by FNIII domains sharing structural similarity (aa 651–927 region) with the corresponding domains in central fiber proteins of siphoviruses Lambda (PDB: 8IYK) and T5 (PDB: 7ZN2). The central alpha-helical shaft domain contained several knob-like domains, four of which are structural homologs of sugar binding domains of glycoside hydrolases (PDB: 2XOM, 2WYS, 3K4Z) and *Klebsiella* phage RAN69 tail spike (PDB: 23SH). The C-terminal region (aa 2,313–2,878) formed the putative receptor binding domain of the fiber and displayed a TNF-like beta sandwich fold domain. This region was selected to construct GFP fusion proteins. However, recombinant expression in *E. coli* was not successful (data not shown).

**Figure 2.**
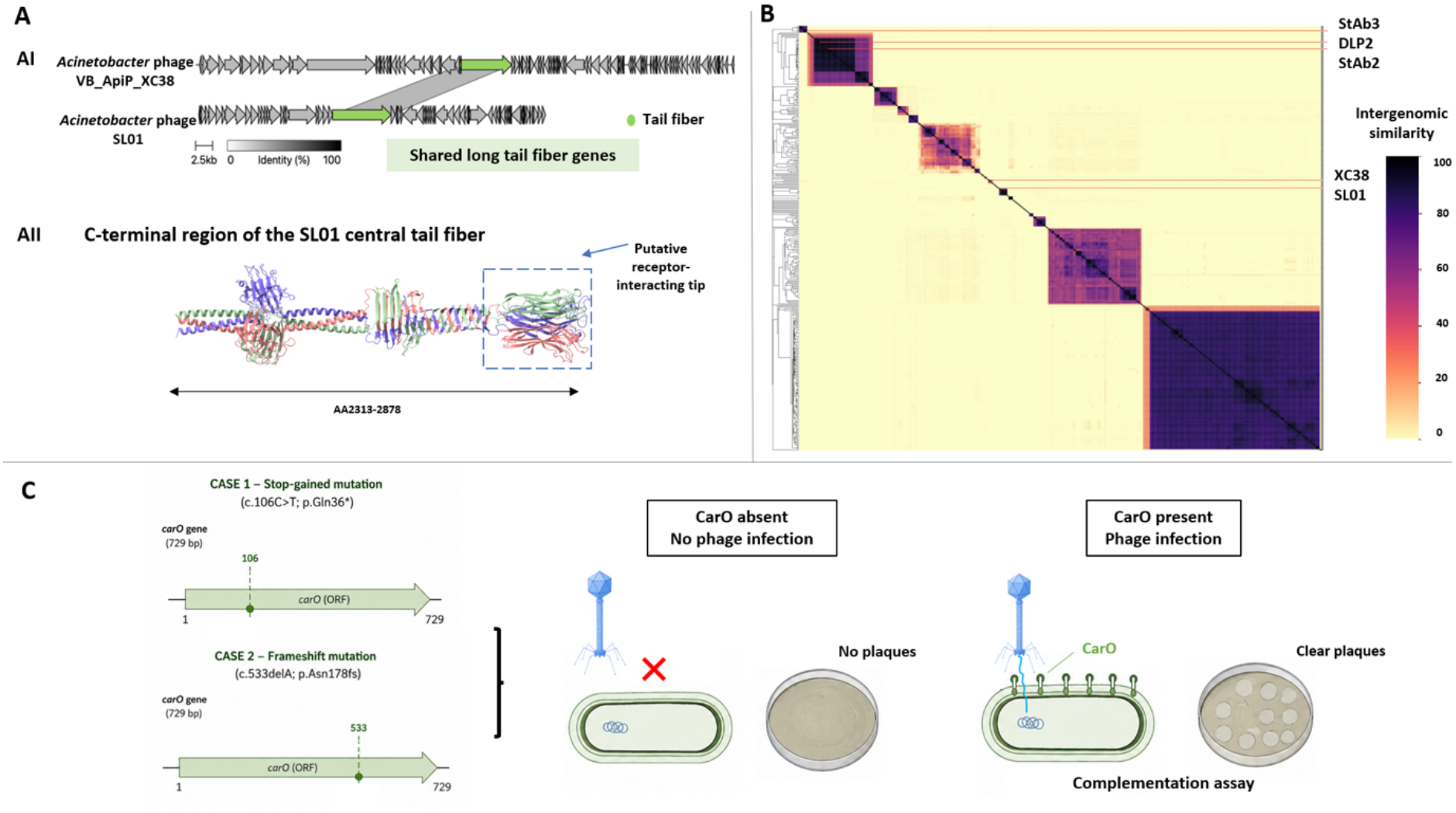
Genomic and structural features associated with CarO recognition by phage SL01. (A) Comparative genomic and structural analysis of the SL01 predicted central tail fiber (AI) Genome comparison between phage SL01 and phage VB_ApiP_XC38, highlighting (green) the only shared gene encoding a putative tail fiber protein. (AII) Structural model of the C-terminal region of the SL01 central fiber (aa 2,313–2,878). The distal tip was identified as structurally analogous to the terminal domain of the Lambda phage tail-tip protein gpJ, suggesting a potential role in host-receptor recognition. (B) Heat map of genome-wide intergenomic similarities among *A. baumannii* phages. Phage SL01 (top of the matrix) exhibits no substantial whole-genome similarity to other known *A. baumannii* phages, classifying it as a genomic orphan (marked with *). (C) Identification and complementation of *carO* mutations associated with phage SL01 resistance.

Searches conducted to assess the genomic relatedness of phage SL01 to other phages using the IMG/VR database yielded only a limited number of short alignments to viral contigs (**Figure 2B**). To confirm if SL01 represented a true orphan genome, vConTACT3 clustering was applied using the INPHARED database (version: 14 April 2025; 28,665 sequence records) where SL01 was predicted to form an independent family separate from all other sequences. Comparative analysis with 377 *Acinetobacter* phages using taxmyPHAGE revealed no significant intergenomic similarity. To examine protein-level relationships, a protein clustering approach was undertaken using MMSeqs2. SL01 formed a single protein cluster with *Acinetobacter* phage XC38 with all remaining proteins classified as unique within the dataset under the clustering conditions used. Collectively, this establishes phage SL01 as representing a new family-level lineage within the class *Caudoviricetes,* for which we propose the name *Yasiviridae* (a formal taxonomic proposal is being prepared for submission to the International Committee on Taxonomy of Viruses).

### Phage SL01 recognizes the *A. baumannii* outer membrane porin CarO

To identify the receptor used by phage SL01, ten KL1 BIMs were isolated and compared with the parental WT strain. Whole-genome sequencing of the BIMs followed by variant analysis using Snippy revealed that resistance to SL01 was consistently associated with mutations in *carO*, which encodes the outer membrane protein CarO. Specifically, resistant mutants carried either a stop codon (c.106C>T; p.Gln36) or a frameshift mutation (c.533delA; p.Asn178fs) (**Figure 2C**). To experimentally investigate whether CarO is involved in phage SL01 infection, a complementation assay was performed using a representative KL1 *carO* mutant. Following introduction of the *carO*-expressing plasmid, phage SL01 infectivity was assessed by spot testing. Clear plaques were observed on the complemented strain after overnight incubation, indicating that restoration of *carO* expression restored susceptibility to SL01. These findings support that SL01 recognizes CarO as a receptor in *A. baumannii* KL1(**Figure 2C**).

Further bioinformatic analysis showed that CarO is highly conserved across *A. baumannii*. Of the six currently described CarO subtypes [19], only subtypes V and VI were absent from the strain collection analysed (**Table S4**). Although no statistically significant association was observed between CarO subtype and phage SL01 susceptibility, the results suggest that SL01 infectivity is not restricted to a specific CarO subtype.

### Complementary activity between capsule-dependent and capsule-tolerant phages delays resistance

A combination strategy was employed by pairing a capsule-dependent phage P1 with the capsule-tolerant phage SL01, leveraging the unique advantage of SL01’s ability to infect both WT and capsule-deficient *A. baumannii* strains. **Figure 3** presents the comparative antibacterial activity of the individual phages and their combination against the *A. baumannii* KL1 strain.

**Figure 3.**
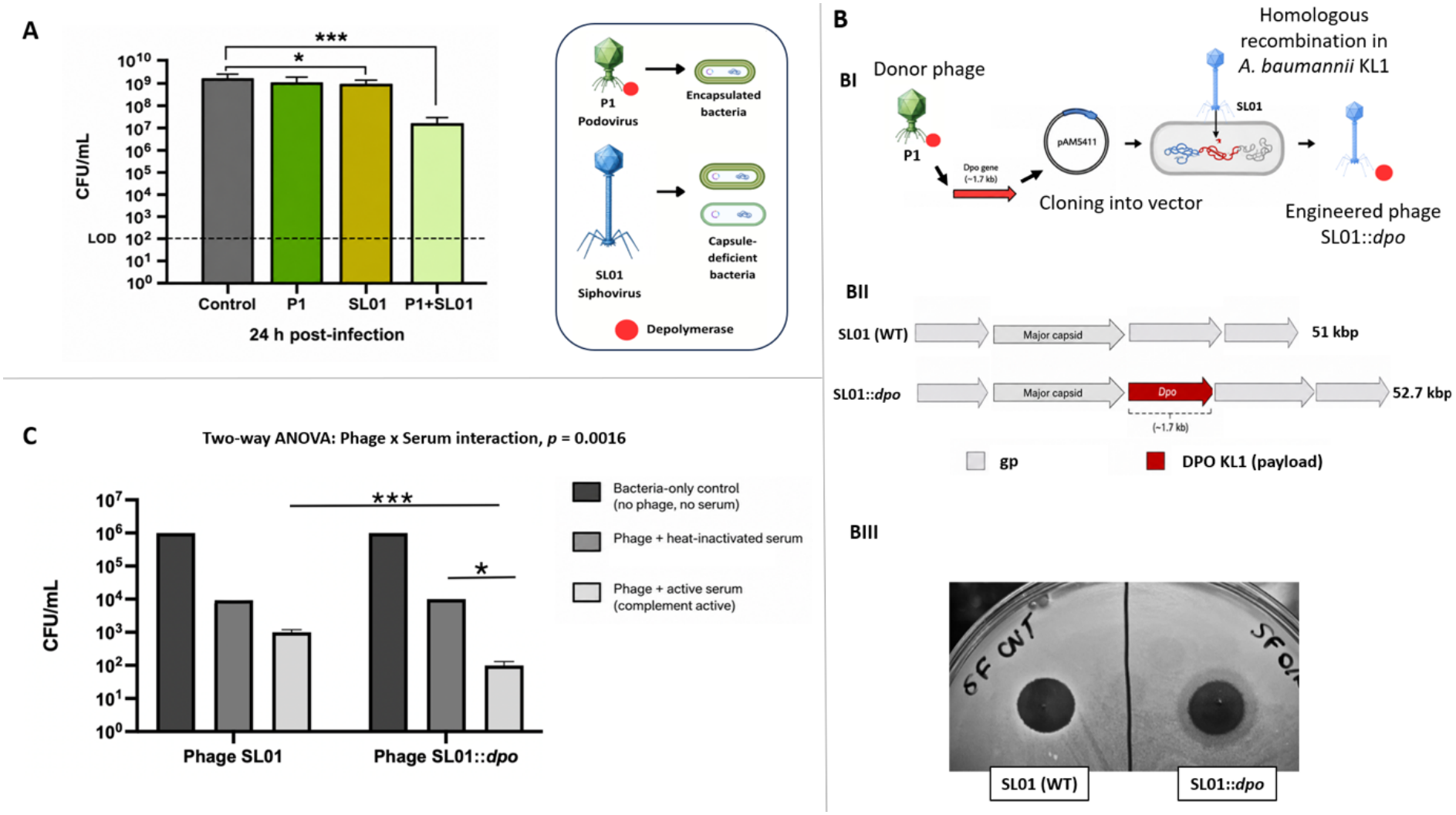
Antibacterial potential of phage SL01 through complementary and synthetic enhancement. (A) Complementary killing of *A. baumannii* KL1. Bacterial concentration at 24 h post-infection with phage P1, SL01, or a P1+SL01 cocktail. Dashed line indicates limit of detection (LOD). Statistical analysis was performed using one-way ANOVA followed by Dunnett’s multiple-comparisons test, comparing each treatment with the untreated control. (BI) Engineering of phage SL01*::dpo*. (BII) Strategy for cloning and inserting the P1-derived depolymerase (DPO, ≈1.7 kb) payload via homologous recombination downstream of the capsid gene. (BIII) Comparison of SL01 WT and SL01*::dpo* plaques, highlighting the halo zone of depolymerase activity. (C) Enhanced antibacterial efficacy of phage SL01::*dpo*. *A. baumannii* KL1 bacterial survival after a 1 h serum killing assay in active vs. heat-inactivated serum. Statistical analysis was performed using two-way ANOVA followed by Tukey’s multiple-comparisons test. The interaction between phage type and serum condition was significant (p = 0.0016). Student’s t-test was used to compare active and heat-inactivated serum conditions within the SL01::*dpo* group. \*\*\**p* < 0.001 and \**p* < 0.05. Three independent experiments were performed, each with three technical replicates. Technical replicates were averaged within each experiment, and the resulting means were used for statistical analysis (n = 3).

In both monophage applications, bacterial regrowth was observed at 24 hours. Bacteria recovered from the P1 and SL01 treatments were resistant to the respective phages when subsequently tested, consistent with the emergence of BIMs [9, 13]. Thus, neither phage P1 or SL01 alone was sufficient to suppress the bacterial population. Notably, the P1-resistant mutant remained susceptible to SL01, supporting the complementary activity of the two phages. In contrast, the phage cocktail P1+SL01 maintained a 2-log or 99% reduction in *A. baumannii* KL1 compared to the control, indicating an additive effect in delaying resistance and improving overall efficacy. In summary, because phage SL01 targets a receptor other than the capsule, it was able to infect *A. baumannii* strains that had developed resistance to the DPO-dependent phage P1 [8, 13, 18]. This complementary targeting of both WT and capsule-deficient strains highlights the advantage of incorporating capsule-tolerant phages into phage cocktails.

### Engineering phage SL01 to express a capsular depolymerase enhances antibacterial efficacy

To improve the antibacterial activity of the phage SL01, we engineered the phage to express a DPO from the capsule-dependent phage P1 via homologous recombination (**Figure 3B**). An N-terminally truncated DPO gene (∼1,662 bp) was cloned into the insertion vector pAM5411. The resulting construct, pAM5411::SL01-*dpo*, was used to facilitate recombination with WT phage SL01 in the host strain. Screening for recombinants identified plaques with enlarged diameters, and subsequent PCR and Sanger sequencing confirmed the successful integration and correct orientation of the DPO gene within the new phage genome, designated SL01::*dpo*.

Functional DPO activity was evaluated using a spot assay on the heavily capsulated *A. baumannii* KL1 strain. Although no halos were visible around individual plaques during recombinant screening, application of 10 µL of SL01::*dpo* resulted in a clear lysis zone surrounded by a visible halo, which was not observed with the parental phage SL01 (**Figure 3B**). This observation confirmed functional DPO activity and its release by the engineered phage.

To assess the potential of DPO expression, a serum killing assay was performed (**Figure 3C**). The engineered phage SL01::*dpo* achieved an approximately one-log reduction in bacterial counts compared with the parental WT phage under active serum conditions. Two-way ANOVA revealed a significant interaction between phage type and serum condition (F(1,8) = 21.99, p = 0.0016), indicating that the effect of serum differed significantly between the two phages. Tukey’s multiple-comparisons test further confirmed significantly lower bacterial counts following SL01::*dpo* treatment compared with SL01 under active serum conditions (*p* = 0.0006). These show that DPO expression enhances the overall antibacterial activity of SL01 in the human serum model, potentially by degrading the bacterial capsule and increasing bacterial susceptibility to serum-mediated killing. Collectively, these findings highlight the synthetic biology strategy for improving lytic activity and immune-sensitizing potential of capsule-tolerant phages.

## DISCUSSION

Most characterized *A. baumannii* phages, such as P1 and StAb1, rely on capsule recognition mediated by tail-associated DPO, making the capsule the dominant known receptor for phage infection in this species [6, 20–22] (**Figure 4**). While this strategy enables efficient infection of heavily encapsulated strains, it also imposes major limitations due to the extreme diversity of capsule loci and the rapid emergence of capsule-deficient escape mutants [8, 9, 17, 18]. More recently, a small number of *A. baumannii* phages were discovered to target non-capsular receptors, expanding our understanding of phage-host interactions. These phages are, however, genomically unrelated to phage SL01 and belong to distinct morphological and taxonomic groups (**Figure 2B**). Phages StAb2 and DLP2 have both been reported to use CarO as a receptor in *A. baumannii* [10, 11, 16, 20] (**Figure 4**). However, their different interactions with capsulated bacteria highlight that receptor usage alone does not determine whether infection is capsule-independent. StAb2 can infect capsule-deficient strains, where CarO is exposed, as well as capsulated strains with specific capsular types, but encodes a predicted DPO which facilitates access to CarO. In contrast, DLP2 can infect both capsulated and capsule-deficient strains, although how it accesses CarO in the presence of the capsule remains unresolved. Another example is phage StAb3, which recognizes an uncharacterized cell-surface glycan, without requiring a DPO, enabling infection irrespective of capsule presence [10, 11, 16, 20] (**Figure 4**).

**Figure 4.**
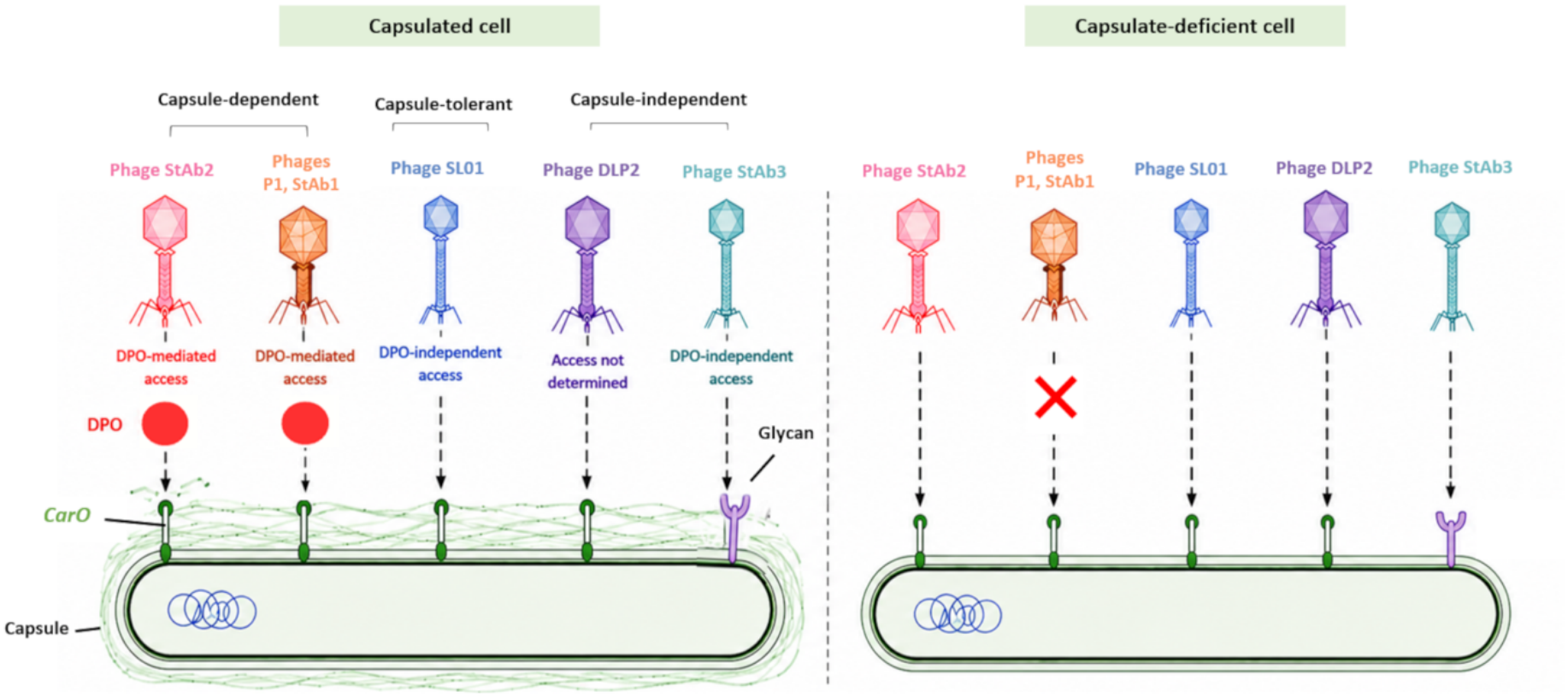
Proposed updated model of phage-*A. baumannii* interactions. Schematic representation of the proposed model of current knowledge of *A. baumannii*-phage interactions, showing that SL01 infects both encapsulated and capsule-deficient cells.

Here, we expand this paradigm by describing SL01, a novel *A. baumannii* capsule-tolerant phage. Morphological and comparative genomic analyses indicate that SL01 represents a highly distinct lineage within the *Caudoviricetes*, for which we propose the establishment of a new family, *Yasiviridae*. Phage SL01 exhibits infectivity across multiple KL types and retains activity against capsule-deficient mutants, as seen before with phages StAb2 and DLP2 (**Figure 4**). However, SL01 may employ a distinct adsorption mechanism that does not rely on DPO-mediated capsule degradation. This difference, together with its phylogenetic distinction, is consistent with the emergence of phage groups adapted to alternative evolutionary infection strategies.

Mechanistically, resistant mutant analysis and complementation assays, collectively support the conclusion that SL01 recognizes CarO as a receptor. Importantly, *carO* is generally more conserved than capsule loci, which likely explains the multiple KL types SL01 infects. It has been proposed that CarO is involved in the uptake of L-ornithine, carbapenems, and other amino acids [11, 23]. More specifically, the absence or alteration of CarO has been associated with antibiotic resistance and impaired L-ornithine uptake, potentially due to changes in outer-membrane permeability [11, 23, 24]. These findings highlight the potential relevance of CarO beyond phage recognition, emphasizing the need to investigate whether phage–host interactions involving CarO could influence other aspects of *A. baumannii* physiology. To our knowledge, SL01 is the first CarO-dependent *A. baumannii* phage for which non-capsular receptor access has been experimentally demonstrated in the absence of detectable DPO-encoding genes and plaque haloes.

Unlike previously characterized CarO-dependent phages, SL01 is a siphovirus and encodes a predicted unusually long central tail fibre. Central tail fibers are widespread among siphoviruses [25]. In wild-type Lambda, the central fiber consists of N-terminal anchor domains, an alpha-helical shaft and C-terminal receptor binding domain [26]. These hallmark features are shared by the SL01 central tail fiber. Structural alignment of the modelled fiber indicated that the N-terminal region (aa 1–927) was predicted to mediate attachment to the baseplate hub proteins, with structural similarity to Lambda-like fibres, particularly in the aa 651–927 region [27]. In contrast to phage Lambda, the central region is elongated and contains several repeated knob-like domains with structural similarity to sugar-binding domains of glycoside hydrolases. The distal C-terminal region of the SL01 long central fiber adopts a TNF-like-folded beta-sandwich architecture resembling the terminal domain of phage Lambda, tail-tip protein gpJ, that is known to bind the outer membrane porin lamB [26]. Together with its distal position, this structural similarity supports the C-terminal region as a candidate domain for CarO recognition. We hypothesize that the long central tail fiber predicted for SL01 may represent a distinctive structural adaptation that could facilitate direct access to the CarO receptor through the capsular layer. This potentially represents an evolutionary adaptation to overcome the constraints imposed by capsule-specific infection, resulting in the capsule-tolerant infection strategy of SL01 when compared to narrow host range capsule dependent *A. baumannii* phages [6].

CarO contains a variable region that underlies its classification into six variants, which are further divided into three groups [19]. CarO variants I–IV differ in their amino acid sequences, with polymorphisms concentrated in variable and hypervariable regions corresponding to surface-exposed loops [19, 23]. These sequence differences have been associated with variations in antigenic properties, oligomer formation, and L-ornithine uptake among CarO variants [19, 23, 28]. Although SL01 was able to infect strains carrying CarO variants III and IV, no significant association was observed between CarO variant and susceptibility to SL01 because of the limited representation of other CarO variants, particularly variants I, II, V, and VI (**Table S4**). An additional factor that may influence SL01 infectivity is the accessibility of CarO at the bacterial surface. In some cases, the presence of the capsule remained an obstacle, and SL01 was only able to infect specific strains when capsule production was reduced [8, 12, 13, 15, 29]. Conversely, in another strain carrying CarO variant IV, SL01 failed to infect both the wild-type strain (NIPH 201) and its BIM (BIM_KL45 (B9)), for which the silica assay indicated a capsule layer thicker than that of the wild type (**Table S3**). Together, this could mean that a thick-layer capsule can still prevent the phage tail from reaching the membrane receptor, as seen before [11, 16, 30].

Phage resistance remains a central challenge in phage therapy. The relevance of targeting alternative receptors was further demonstrated by combining SL01 with the capsule-dependent phage P1 in *A. baumannii KL1*. This combination delayed bacterial regrowth and reduced the emergence of resistance compared to monophage treatments. The observed additive effect derives from complementary receptor targeting while capsule-dependent phages select for capsule-deficient escape mutants, those mutants remain susceptible to SL01. Conversely, SL01 maintains activity independently of capsule production, effectively restricting evolutionary escape routes. Similar principles have been proposed in other pathogens [31], but our findings demonstrate their applicability in *A. baumannii* using mechanistically distinct phages.

Beyond its natural properties, SL01 also proved to be a flexible engineering platform. Introduction of a heterologous DPO generated the recombinant phage SL01::*dpo*, which exhibited enhanced lytic activity, larger plaques with halo formation [32, 33], and significantly improved bacterial clearance in serum bactericidal assays [34, 35]. This highlights how capsule-tolerant phages can be synthetically augmented to combine broad receptor accessibility with capsule-degrading activity. Such modular engineering strategies may help overcome both receptor variability and immune protection barriers during infection.

Overall, this study expands our understanding of phage-host interactions in *A. baumannii* by identifying a novel phage lineage exhibiting a distinct evolutionary solution to the capsule-specificity challenge for CarO-dependent phages. SL01 appears capable of infecting capsulated strains in the absence of detectable DPO activity, suggesting a potential alternative adsorption strategy for receptor access. Our findings support a revised view of phage-*A. baumannii* interactions in which multiple surface structures can independently support productive infection, opening new possibilities for designing broader, more evolutionarily resilient phage therapeutics.

## MATERIAL AND METHODS

### Bacterial strains, culture conditions and bacteriophages

Thirty *A. baumannii* strains (**Table S1**) were used for phage isolation and five of them for the generation of bacteriophage-insensitive mutants (BIMs) (**Table S2**) [36]. Bacteria were routinely cultured in lysogeny broth (LB) or tryptic soy broth (TSB) at 37 °C with agitation at 120 rpm. Furthermore, capsule-dependent *A. baumannii* phages from our collection were also included in this study [6, 22, 37]: KL1 phage P1 (NC_042006), KL2 phage B3 (NC_042004), KL144 phage F70 (OQ378314), KL45 phage B9 (MH133207), KL144 phage P2 (NC_042007) and KL239 phage 3043 (MZ593174).

### Isolation of capsule-tolerant phages

Phages were isolated using an enrichment-based protocol adapted from [6], modified by employing capsule-deficient *A. baumannii* strains as hosts to facilitate isolation of capsule-tolerant phages. Capsule-deficient strains were generated by infecting each parental strain with 10 µL (10^8^ PFU/mL) of its corresponding DPO-dependent phage mixed with 100 µL of host culture, and spreading onto LB agar overlaid with TSB top agar. Following overnight incubation at 37 °C, resistant colonies were purified by three successive streaks on fresh LB agar. Capsule deficiency was confirmed by loss of susceptibility to the original capsule-dependent phage.

Validated capsule-deficient strains were then used as hosts to enrich for phages from wastewater samples. Plaques were examined for morphology, including the presence or absence of halos, indicative of DPO activity. High-titer stocks were prepared by scraping lysed lawns into 2.5 mL SM buffer (100 mM NaCl, 10 mM MgSO₄, 50 mM Tris-HCl, pH 7.5), centrifuging (9,000 × g, 10 min, 4 °C), and filter-sterilizing (0.22 µm).

### Validation of capsule deficiency

Capsule loss in BIMs was confirmed by (i) silica density gradient centrifugation and (ii) serum killing assays. For density gradients [38], overnight cultures (1 mL) were centrifuged (5,000 × g, 5 min), resuspended in 0.9% (w/v) NaCl, and layered on a two-step LUDOX® Colloidal Silica gradient (250 µL 50% LUDOX under 250 µL 30% LUDOX). After centrifugation (3,000 × g, 30 min), gradient positions were photographed immediately.

Serum killing assays were performed as described [21]. Human serum was centrifuged (5,000 × g, 15 min, 4 °C) and stored on ice. Bacterial suspensions (∼10⁶ CFU/mL) were incubated with 10 µL fresh serum at 37 °C for 1 h. Heat-inactivated serum (56 °C, 30 min) was used as a control. Samples were plated after serial dilution, and CFU enumerated after overnight incubation. All experiments were performed in triplicate.

### Host range and efficiency of plating (EOP)

Phage host range was determined using spot assays. WT and BIM strains were spread on TSB agar, and serial 10-fold dilutions of phage suspensions (starting at 10⁸ PFU/mL) were spotted onto lawns and incubated overnight at 37 °C. EOP was calculated as the ratio of titer on the test strain to that on the propagation host. Lysis from without was recorded separately when diffuse lysis without discrete plaques was observed, particularly at high phage concentrations. Interactions were categorized as: High (EOP ≥ 0.5), Moderate (0.1 < EOP < 0.5), Low (EOP ≤ 0.1), Lysis from without, or No infection.

### Phage replication kinetics

Phage SL01 interaction with its host (*A. baumannii* KL1) was characterized by one-step growth assays. Cultures were grown to OD₆₀₀ ≈ 0.4, pelleted, resuspended in TSB, and infected at MOI 0.001. After 5 min adsorption, cells were centrifuged, resuspended in fresh TSB, and and sampled at 10 min intervals over 100 min for plaque assay. All experiments were performed in triplicate.

### Transmission electron microscopy (TEM)

Phage morphology was examined by TEM [39]. High-titer lysates (1 mL) were centrifuged (20,000 × g, 1 h, 4 °C), pellets resuspended in tap water and adsorbed onto carbon/Formvar-coated copper grids. Grids were negatively stained with 2% uranyl acetate and imaged on a JEOL JEM-1400 microscope. Measurements were taken from five virion particles.

### Phage genome sequencing and annotation

Phage DNA was extracted by phenol–chloroform [40]. Libraries (∼350 bp) were prepared using the VAHTS Universal Plus DNA Library Prep Kit and sequenced (Illumina NovaSeq, Biomarker). Reads were assembled in Geneious Prime v2019.2.3 (medium–low sensitivity). Annotation used Pharokka v1.3.2, BLASTp, and HHpred (Pfam-A_v36; E-value < 10⁻⁵). Genomic synteny was visualized with Clinker. Lifestyle predictions were generated with PhageAI and Phagenomics (https://app.phage.ai, https://www.phagenomics.net, accessed 2 July 2026), and putative depolymerase genes identified with HHpred (https://toolkit.tuebingen.mpg.de/tools/hhpred, accessed July 2026), DepoScope (https://github.com/dimiboeckaerts/DepoScope, accessed July 2026) and PhageDPO (https://bit.ly/phagedpo, accessed July 2026). Default parameters were used unless stated.

### Comparative genomics

Phage SL01 was clustered with genome sequences from the INPHARED [41] database (version 14Apr2025) using vConTACT3 [42] to identify related genomes.

Subsequently, the genome sequences of 377 bacteriophages infecting *A. baumannii* were retrieved from GenBank and reannotated using Pharokka with prodigal gene calling to provide a standardised dataset. Custom python scripts were then used to extract all proteins and perform clustering with MMSeqs2 [43] applying thresholds of 50% minimum sequence identity and coverage. Protein clusters were mapped against each genome to create a binary presence/absence matrix and calculate of Jaccard similarity values based on the proportion of shared protein clusters between genomes. At the nucleotide level, taxmyPHAGE [44] was used to calculate intergenomic similarity between all pairs of genomes. Visualisations of protein cluster distribution and intergenomic similarity matrices were generated using the Seaborn python library.

### Bacterial challenge assay

Phage efficacy and resistance development were evaluated by infecting mid-log *A. baumannii* KL1 (∼10⁶ CFU/mL) with phage P1 (capsule-dependent), SL01 (capsule-tolerant), or both (MOI = 1 for all scenarios). SM buffer served as control. Samples were collected at 24 h post-infection for CFU enumeration. Triplicate assays were performed.

### Identification of host Phage Receptor

Ten spontaneous phage SL01-resistant mutants were isolated and sequenced. Genomic DNA was extracted (Quick-DNA Fungal/Bacterial Miniprep Kit), libraries prepared with VAHTS Universal Plus DNA Library Prep Kit, and sequenced (Illumina NovaSeq, 150 bp paired-end). Reads were mapped to the reference genome with Snippy (v4.6.0), variants called with samtools (minimum 5× coverage) and verified in Geneious Prime v2019.2.3 (Biomatters Ltd). The 729-bp *carO* gene (NZ_KB849937.1:151449–151904) was PCR-amplified using Phusion DNA Polymerase (Thermo Scientific) and cloned into the pAM5411 vector using the GenBuilder™ Plus Cloning Kit (GenScript). The insert was sequence-verified by Eurofins Genomics, and the resulting plasmid was electroporated into an SL01-resistant *A. baumannii* mutant. Phage SL01 infectivity was subsequently assessed by spot testing on the wild-type (WT) and complemented strains.

### Bioinformatic analysis of CarO

ORFs were predicted using EMBOSS getorf v6.6.0 [45] and the predicted proteins were blasted against six reference *carO* sequences downloaded from UniProt using DIAMOND blastp v2.1.11 [46], which we used for identifying the different CarO types. The reference sequences represented six CarO variants: Variant I (strain Ab21; accession DQ309875), Variant II (strain Ab244; accession AY684798), Variant III (strain Ab413; accession FJ652395), Variant IV (strain Ab253; accession EF537047), Variant V (strain 146457; accession EXB49165) and Variant VI (strain 1461402; accession EXB34375).

### Protein structure modelling

The three-dimensional structure of the putative central tail fiber protein of SL01 (protein ID YFW67038.1) was predicted using ColabFold (v1.6.3) running AlphaFold2-multimer [43]. Multiple sequence alignments (MSAs) were generated using MMseqs2 against standard genetic databases. Structural models were evaluated and ranked based on their predicted Local Distance Difference Test (pLDDT) confidence scores and Template Modeling (TM) scores. The final representative trimeric models were selected based on the highest average pLDDT and optimal TM-score metrics. Structures were analysed and visualized using UCSF ChimeraX and compared against known proteins using FoldSeek [47] and DALI [48] (accessed September 2026).

### Phage engineering via homologous recombination

#### Homologous recombination

To enhance antibacterial activity, phage SL01 was engineered to express the capsular DPO gene (gp43, residues 197–749) from phage P1 (accession number NC_042006) [6, 32, 49]. The gene was cloned into pAM5411 using Golden Gate assembly with 45 bp homology arms for site-specific insertion, between nucleotides 8,716 and 8,762, downstream of the major capsid protein encoding gene (**Table S5**). A strong synthetic RBS (5′-GAGGAGGTAAATATAT-3′) was included. Electrocompetent *A. baumannii* cells were transformed with pAM5411::SL01-*dpo* (2.5 kV, 25 µF, 180 Ω) and plated on kanamycin (50 µg/mL) LB agar. Overnight cultures were grown in LB + kanamycin to OD₆₀₀ ≈ 0.1, then infected with SL01 at MOI 0.1 and incubated for 24 h. Lysates were centrifuged (9,000 × g, 10 min) and filter sterilized. Lysates were plated on KL1 lawns and incubated overnight at 37 °C. Plaques were screened for depolymerase activity (halo formation). Although no halos were observed in individual plaques, recombinant plaques exhibited larger diameters. Plaque PCR with depolymerase primers was performed to confirm insertions. Positive bands were sequenced to verify correct integration.

#### Serum bactericidal assay

To assess the effect of depolymerase expression on serum sensitivity, bacterial suspensions (∼10⁶ CFU/mL) were incubated with serum (8 µL) and either parental SL01 or engineered SL01::*dpo* (1 µL of 10⁶ PFU/mL corresponding to a MOI of 1) for 1 h at 37 °C. Heat-inactivated serum served as control. Samples were plated after serial dilution for CFU enumeration. All experiments were performed in triplicate.

### Statistics and Reproducibility

Statistical analyses were conducted using GraphPad Prism v10.6.1 (GraphPad Software). Data are presented as mean ± standard deviation (SD), with 3 independent biological replicates (n = 3), each performed on a separate day, per experimental group.

For the phage cocktail experiment, differences among experimental groups were assessed using one-way analysis of variance (ANOVA), followed by Dunnett’s multiple-comparisons test to compare each phage treatment with the untreated control. Statistical significance was set at p < 0.05.

EOP distributions among CarO variants were compared using the Kruskal–Wallis test. The association between CarO variant and phage susceptibility, classified according to EOP results, was assessed using the Fisher–Freeman–Halton exact test. Statistical significance was set at *p* < 0.05.

For comparisons involving two independent factors, two-way ANOVA was performed, followed by Tukey’s multiple-comparisons test where appropriate. Serum killing assay data were analysed using two-way ANOVA, with phage type and serum condition as independent factors. An additional two-tailed Student’s t-test was used to compare active and heat-inactivated serum conditions within the SL01::*dpo* group. A *p*-value < 0.05 was considered statistically significant.

## Data Availability

The complete genome sequence of the *Acinetobacter* phage SL01 has been deposited in GenBank under the accession number PZ531044.

## Code Availability

The code used in this study is available from the corresponding author upon request.

## Acknowledgments

This study was supported by the Portuguese Foundation for Science and Technology (FCT) under the scope of the strategic funding of UID/04469/2025 research unit, https://doi.org/10.54499/UID/04469/2025 and by LABBELS – Associate Laboratory in Biotechnology, Bioengineering and Microelectromechanical Systems, LA/P/0029/2020, https://doi.org/10.54499/LA/P/0029/2020. We also thank Gabriel Abreu for his initial assistance with the bioinformatic analyses.

## Author Contributions

S.L. performed phage isolation, host range, BIM characterisation, receptor identification, phage engineering and the antibacterial assays. D.T. performed the comparative genomic and taxonomic analyses. M.V. and L.F. performed the central tail fiber structural modelling. V.B.M. and B.K. performed the CarO analysis and contributed to the evaluation of phage susceptibility in selected *A. baumannii* strains. H.O. supervised the study and acquired funding. S.L. and H.O. wrote the manuscript with input from all authors.

