## Supplementary Information (Tables S1-S5 and Figures S1-S4) for "A capsule-tolerant *Acinetobacter baumannii* phage infects via the outer membrane porin CarO and tolerates insertion of a capsular depolymerase payload"

Hugo Oliveira (hugooliveira@ceb.uminho.pt); Tel. + 351 253 604 419

### Supplementary Material

#### Supplementary Tables

**Supplementary Table S1.** *Acinetobacter baumannii* strains used in this study.

**Supplementary Table S2**. Isolation of *A. baumannii* BIMs.

**Supplementary Table S3.** Capsular phenotype assessment of *A. baumannii* BIMs.

**Supplementary Table S4.** CarO variants of the *A. baumannii* strains used to assess susceptibility to phage SL01.

**Supplementary Table S5.** List of primers.

#### Supplementary Figures

**Supplementary Figure S1.** Density dependent gradient analysis of *A. baumannii* BIMs.

**Supplementary Figure S2.** Serum-killing assay results using BIMs isolated from capsule-dependent (P1, B3, 3043, B9 and P2) and capsule-tolerant (SL01) phages.

**Supplementary Figure S3.** One-step growth curve of *Acinetobacter* phage SL01.

**Supplementary Figure S4.** Structural modelling of the SL01 central fiber.

### Tables

**Supplementary Table S1. *Acinetobacter baumannii* strains used in this study**. Capsular type of *A. baumannii* strains used in this study are listed with their respective accession number.

| K-type | Strain ID | Accession Number |
| --- | --- | --- |
| KL1 | NIPH 290 | PRJNA183252 |
| KL2 | NIPH 2061 | PRJNA183315 |
| KL3 | ATCC17978 | PRJNA17477 |
| KL7 | H202 | PRJNA631984 |
| KL9 | NIPH 528 | PRJNA183254 |
| KL11 | J9 | PRJNA472828 |
| KL15 | A85 | PRJNA269083 |
| KL19 | RBH2 | PRJNA893697 |
| KL22 | Ab93 | PRJNA938102 |
| KL30 | NIPH 190 | PRJNA183300 |
| KL33 | NIPH 67 | PRJNA183255 |
| KL35 | LUH5535 | PRJNA893697 |
| KL37 | NIPH 146 | PRJNA183317 |
| KL43 | NIPH 60 | PRJNA183299 |
| KL44 | NIPH 70 | PRJNA183253 |
| KL45 | NIPH 201 | PRJNA183260 |
| KL46 | NIPH 329 | PRJNA183257 |
| KL47 | NIPH 601 | PRJNA183256 |
| KL48 | NIPH 615 | PRJNA183316 |
| KL49 | NIPH 1734 | PRJNA183314 |
| KL57 | BAL_212 | KY434631.1 |
| KL73 | SGHO703 | - |
| KL77 | Ab87 | PRJNA541822 |
| KL83 | LUH5538 | KC526898.2 |
| KL84 | Ab79 | PRJNA917695 |
| KL85 | Ab100 | PRJNA542047 |
| KL101 | Ab49 | PRJNA917695 |
| KL120 | MJH152 | - |
| KL144 | NIPH 76 | PRJNA842650 |
| KL239 | Ap45 | PRJNA750264 |

**Supplementary Table S2**. **Isolation of *A. baumannii* BIMs**. BIMs obtained in this study are listed along with the phages used for their isolation.

| Strain | Phage used to isolate BIM | BIM |
|---|---|---|
| KL1 | Capsule-tolerant phage SL01 | BIM_KL1 (SL01) |
| | Capsule-dependent phage P1 | BIM_KL1 (P1) |
| KL2 | Capsule-dependent phage B3 | BIM_KL2 (B3) |
| KL45 | Capsule-dependent phage B9 | BIM_KL45 (B9) |
| KL144 | Capsule-dependent phage P2 | BIM_KL144 (P2) |
| KL239 | Capsule-dependent phage 3043 | BIM_KL239 (3043) |

**Supplementary Table S3**. **Capsular phenotype assessment of *A. baumannii* BIMs**. Capsular characteristics of the BIMs were inferred based on a silica gradient test. The predicted capsular phenotype reflects the relative level of capsulation observed in each BIM.

| BIM | Type of phage used to isolate BIM | Capsular prediction |
|---|---|---|
| BIM_KL1 (SL01) | Capsule-tolerant | Thin capsulation |
| BIM_KL1 (P1) | Capsule-dependent | Capsular deficiency |
| BIM_KL2 (B3) | Capsule-dependent | Capsular deficiency |
| BIM_KL45 (B9) | Capsule-dependent | High capsulation |
| BIM_KL144 (P2) | Capsule-dependent | Capsular deficiency |
| BIM_KL239 (3043) | Capsule-dependent | Capsular deficiency |

**Supplementary Table S4. CarO variants of the *A. baumannii* strains used to assess susceptibility to phage SL01.**

| Strain ID | CarO variant | Efficiency of plating (EOP)* | EOP binary* |
| --- | --- | --- | --- |
| NIPH 290 | III | 1.0 | 1 |
| NIPH 2061 | III | 0.0 | 0 |
| ATCC17978 | IV | 0.0 | 0 |
| H202 | III | 0.0 | 0 |
| NIPH 528 | III | 0.0 | 0 |
| J9 | IV | 0.0 | 0 |
| A85 | III | 0.0 | 0 |
| RBH2 | III | 0.0 | 0 |
| Ab93 | III | 0.0 | 0 |
| NIPH 190 | IV | 0.0 | 0 |
| NIPH 67 | IV | 0.0 | 0 |
| LUH5535 | III | 0.0 | 0 |
| NIPH 146 | IV | 0.0 | 0 |
| NIPH 60 | IV | 0.0 | 0 |
| NIPH 70 | IV | 0.0 | 0 |
| NIPH 201 | IV | 0.0 | 0 |
| NIPH 329 | I | 0.0 | 0 |
| NIPH 601 | IV | 0.0 | 0 |
| NIPH 615 | II | 0.0 | 0 |
| NIPH 1734 | III | 0.0 | 0 |
| BAL_212 | - | 0.0 | 0 |
| SGHO703 | - | 0.0 | 0 |
| Ab87 | III | 0.0 | 0 |
| LUH5538 | - | 0.0 | 0 |
| Ab79 | III | 0.0 | 0 |
| Ab100 | III | 0.2 | 1 |
| Ab49 | III | 0.1 | 1 |
| MJH152 | - | 0.0 | 0 |
| NIPH 76 | IV | 0.0 | 0 |
| Ap45 | IV | 0.4 | 1 |

* Statistical analysis: EOP distributions among CarO variants were compared using the Kruskal–Wallis test ($H = 0.364$, $p = 0.948$). The association between CarO variant and EOP-based

susceptibility was assessed using the Fisher–Freeman–Halton exact test ($p = 1.000$). No statistically significant association was observed.

**Supplementary Table S5. List of primers.** Primers for *Acinetobacter* P1 depolymerase amplification (accession number YP_009610482.1) and phage SL01 engineering assay.

| Primer | Sequence (5’-3’) |
| --- | --- |
| Forward | caccacaggtctcgctagGTTCTGGTGAAGATCTATAATTCAATGACGGCCAGCCTTG<br>AGTACGAGGAGGTAAATATATATGAATCCAAATTTAGATATGAGTGGATG |
| Reverse | caccacaggtctcgagctTTTCTTTAAAGGCATGTTTGCGTACTCCTAAAGGCCAGCG<br>TTATGTAGCTTGTACGTTCCC |

#### Figures

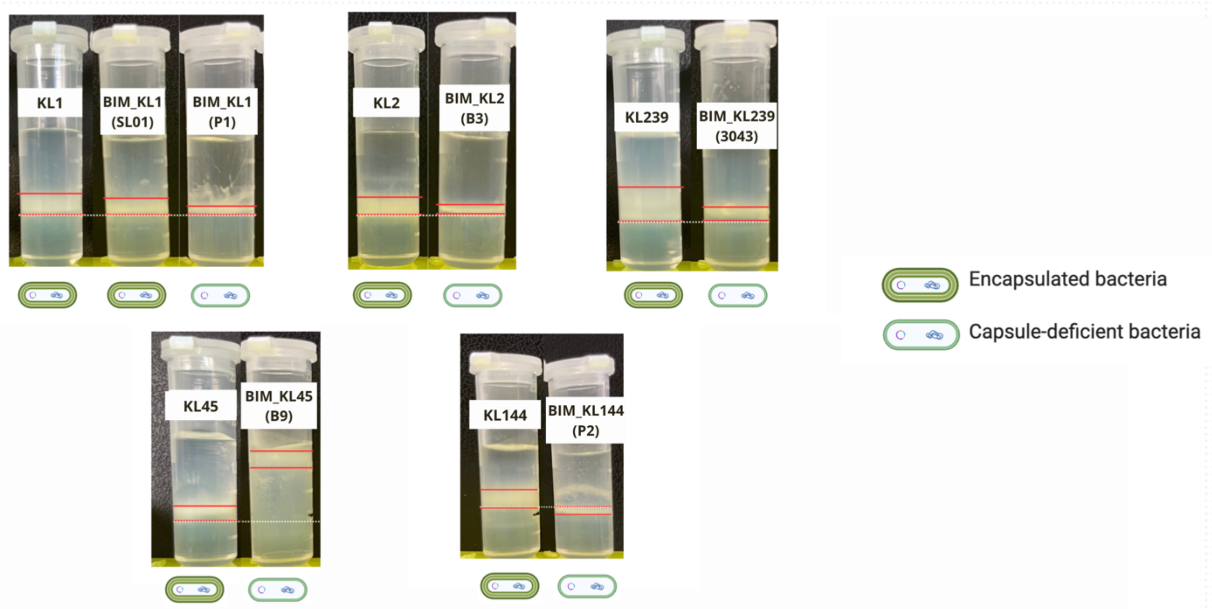


**Supplementary Figure S1. Density dependent gradient analysis of *A. baumannii* BIMs**. Bacterial cells were subjected to a density-dependent gradient test to assess capsulation. Wild-type strains (positive control for the presence of capsule) formed a prominent band in the middle of the tube, consistent with typical capsule thickness. In contrast, BIMs displayed a fainter and thinner band at the same position, reflecting a decrease in capsule density and reduced polysaccharide production relative to the wild type, with an exception of BIM_KL45 (B9) that overproduced the capsule. An illustration of capsular prediction was added beneath each photo.

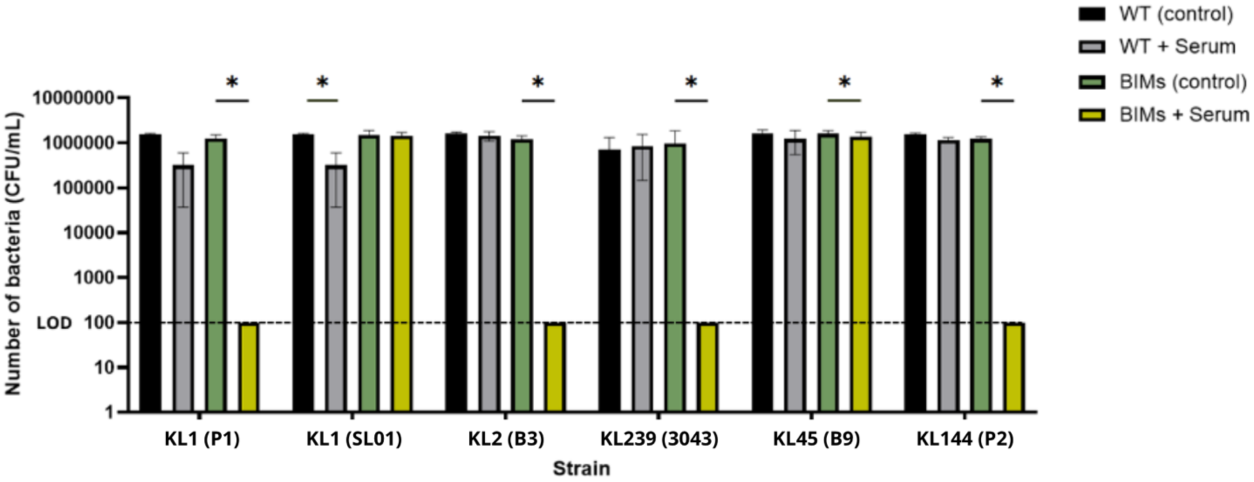


**Supplementary Figure S2. Serum-killing assay results using BIMs isolated from capsule-dependent (P1, B3, 3043, B9 and P2) and capsule-tolerant (SL01) phages**. Viable bacterial counts following serum exposure are shown by yellow bars. For some BIMs, bacterial counts fell below the limit of detection (LOD; 100 CFU/mL), indicated by the dashed line, and no colonies were recovered from the corresponding agar plates. Error bars represent standard deviation for three repeated experiments. Significance between control and each phage application was determined by unpaired Student’s t-test. *Statistically different ($P < 0.01$).

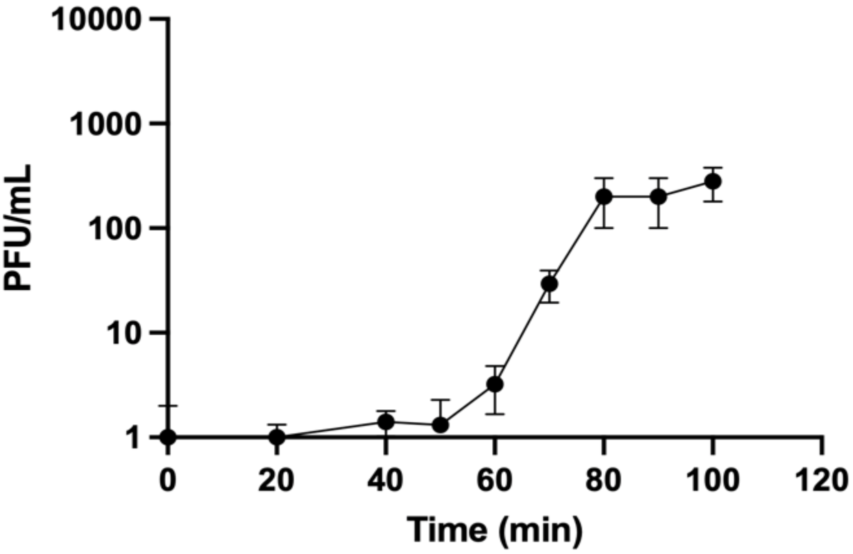


**Supplementary Figure S3. One-step growth curve of *Acinetobacter* phage SL01**. KL1 cells were infected by phage SL01 at MOI 0.001. Error bars represent standard deviation for three repeated experiments.

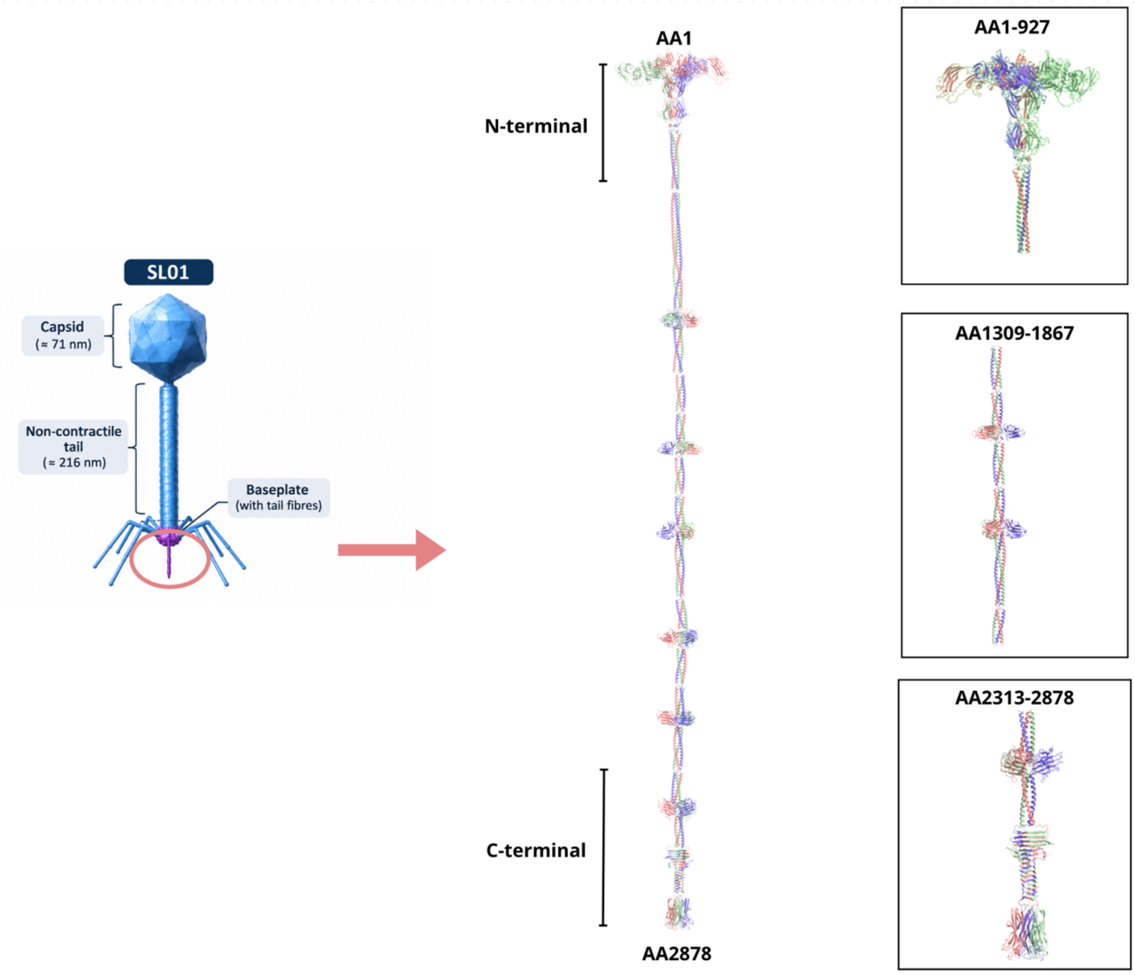


**Supplementary Figure S4. Structural modelling of the SL01 central fiber.** The predicted full-length SL01 central fiber is shown on the left, with the N-terminal and C-terminal regions indicated. Selected regions are shown at higher magnification on the right: **AA1–927**, corresponding to the N-terminal region probably involved in anchoring the fiber to the baseplate hub; **AA1309–1867**, containing repeated knob-like structural domains, including a domain showing structural similarity to sugar-binding domains of glycoside hydrolases, and **AA2313–2878**, corresponding to the C-terminal region, whose distal tip displays structural similarity to the Ig-like domain of gpJ from bacteriophage lambda and represents a candidate region for host-receptor interaction.
